# Alternative splicing within *Bemisia tabaci* OBP2 decouples detoxification from chemoreception

**DOI:** 10.64898/2026.12.03.771113

**Authors:** Yuxiang Sun, Cheng Gong, Muhammad Haseeb Ahsan, Xuguo Zhou, Hangwei Liu, Chen Luo

## Abstract

Alternative splicing expands proteomic diversity and enables insects to adapt rapidly to chemical and environmental stresses. Odorant-binding proteins (OBPs) are classical mediators of chemoreception that have also been implicated in xenobiotic processing. Here, we report that alternative splicing of the BtabOBP2 locus in *Bemisia tabaci* generates two functionally distinct isoforms with a strict division of labor. Recombinant protein binding assays revealed that BtabOBP2a selectively binds neonicotinoid insecticides (imidacloprid and dinotefuran), whereas BtabOBP2b exclusively binds plant volatiles, specifically β-caryophyllene and linalool. Functional validation via RNA interference and bioassays demonstrated that BtabOBP2a mediates neonicotinoid resistance, while BtabOBP2b governs olfactory responses to host plant semiochemicals. Intriguingly, both isoforms are co-upregulated in resistant populations and upon insecticide exposure, likely due to shared cis-regulatory elements. This co-upregulation may underlie the enhanced olfactory sensitivity to plant volatiles observed in resistant whiteflies. These findings demonstrate how alternative splicing decouples detoxification from chemoreception within a single locus and highlight BtabOBP2 as a dual-action target for RNAi-based pest management practices.

## 1. Introduction

Alternative splicing (AS) is a key post-transcriptional mechanism that generates multiple mRNA isoforms from a single gene, significantly expanding proteomic diversity and facilitating rapid adaptation to environmental stresses ^1^. In insects, AS regulates critical processes including sexual differentiation, development, and stress responses. The doublesex (*dsx*) gene in *Drosophila* serves as a central regulator of sexual development. Its sex-specific splicing produces male- or female-specific isoforms that orchestrate the distinct developmental programs underlying sexual differentiation ^2,3^. The polysaccharide monooxygenases (LPMO15s) in *Locusta migratoria* give rise to two functionally distinct splice variants: LmLPMO15-1b mediates degradation of the old foregut cuticle, while LmLPMO15-1a plays a specialized role in dismantling the tracheal cuticle ^4^.

The insect olfactory system is fundamentally dedicated to chemoreception, serving as the primary mechanism for detecting and interpreting a wide spectrum of chemicals ^5^. A range of pivotal genes is implicated in the insect olfactory system, including odorant binding proteins (OBPs), chemosensory proteins (CSPs), odorant receptors (ORs), and ionotropic receptors (IRs). These gene families compose a coordinated process that enables the detection, transport, and transduction of olfactory signals ^6–9^. Harnessing the insect olfactory system has been a major focus in developing efficient and eco-friendly pest control strategies ^10,11^. OBPs are small, water-soluble proteins crucial to the insect olfactory system, primarily localized in the lymph of chemosensory sensilla, such as those in the antennae. They specifically bind and transport hydrophobic odorant molecules (e.g., pheromones, plant volatiles), facilitating their transport through the aqueous lymph to ORs. This process initiates olfactory signal transduction, thereby mediating essential behaviors including host foraging, mate location, and predator avoidance ^12^. Recent research has consistently demonstrated that OBPs possess broader physiological functions. Among these, a noteworthy revelation is the active participation of OBPs in the processing of pesticide resistance. For example, OBP18 in *Spodoptera frugiperda*, highly expressed in larval cuticle and binding to multiple insecticides, plays an uncommon role in increasing larval susceptibility to these insecticides ^13^; in the oriental fruit fly (*Bactrocera dorsalis*), OBP28a-2, which is highly expressed in the legs, is involved in the resistance to malathion ^14^. The versatile roles of OBPs position them as promising targets for insecticide development, underscoring their substantial research value and potential for practical applications in controlling insect pests. However, whether AS of OBPs contributes to the co-evolution of insecticide resistance and olfactory adaptation remains largely unexplored.

The tobacco whitefly, *Bemisia tabaci* (Gennadius), is one of the most destructive global agricultural pests, which causes enormous economic losses by direct feeding and transmission of over 300 plant viruses ^15,16^. *B. tabaci* causes substantial crop damage by phloem sap feeding and serves as a vector for devastating plant viruses such as cotton leaf curl virus (CLCV) and tomato yellow leaf curl virus (TYLCV) ^17,18^. Neonicotinoid insecticides, particularly imidacloprid and dinotefuran, have been widely applied for whitefly control due to their high efficiency, broad spectrum and low mammalian toxicity. However, intensive application has led to widespread resistance, threatening sustainable pest management ^19^.

In *B. tabaci*, extensive research has been conducted on the olfactory mechanisms ^20–22^, and eight OBP genes have been identified ^23,24^, with several shown to bind plant volatiles and mediate host interactions. BtabOBP1 could recognize R-Curcumene, a volatile compound emitted by wild tomato species that exhibits repellent activity against whiteflies ^25^; BtabOBP2 recognizes neophytadiene, a compound whose expression is upregulated in whiteflies following infection by Tomato chlorosis virus (ToCV) ^26^; BtabOBP3 could bind with D-limonene ^27^; BtabOBP1 and BtabOBP4 interact with β-ionone ^28^. However, systematic investigation of OBP splicing variants and their potential roles in insecticide resistance is lacking. Here, we hypothesized that AS of a key OBP gene may drive functional divergence. To test this, we performed genome-wide identification of OBP splicing variants in *B. tabaci*, and functionally characterized two major isoforms of BtabOBP2. The results demonstrate that BtabOBP2a is involved in neonicotinoid insecticide resistance, while BtabOBP2b mediates plant volatile recognition, and that their co-upregulation may enhanced the olfactory sensitivity in resistant populations. This study provides novel insights into the molecular basis of insect adaptation and offers a dual-target strategy for whitefly control.

## 2. Results

### 2.1 Comprehensive Identification of OBPs Splice Variants in *B. tabaci*

While genome-wide identification of *B. tabaci* OBPs has been reported ^9,24^, the functional implications of their alternative splicing remain unexplored. By integrating genomic and transcriptomic analyses, we confirmed eight canonical OBP genes and identified novel splice variants in BtabOBP2, BtabOBP4, and BtabOBP6 (Table 1), all of which were validated by PCR (Fig. S1). The most striking divergence was observed in BtabOBP2, which generated two isoforms with distinct architectures (Fig. 1A). Compared to the full-length BtabOBP2b, BtabOBP2a exhibited an internal truncation resulting from the exclusion of exons 4, 5, and 6, leading to a deletion of 98 amino acids. This structural variation likely alters the conformation of the ligand-binding pocket, suggesting a potential for functional specialization between the two isoforms. In contrast, the splice variants of BtabOBP4 and BtabOBP6 differed only in their terminal exons, implying high functional redundancy (Fig. 1A).

**Figure 1.**
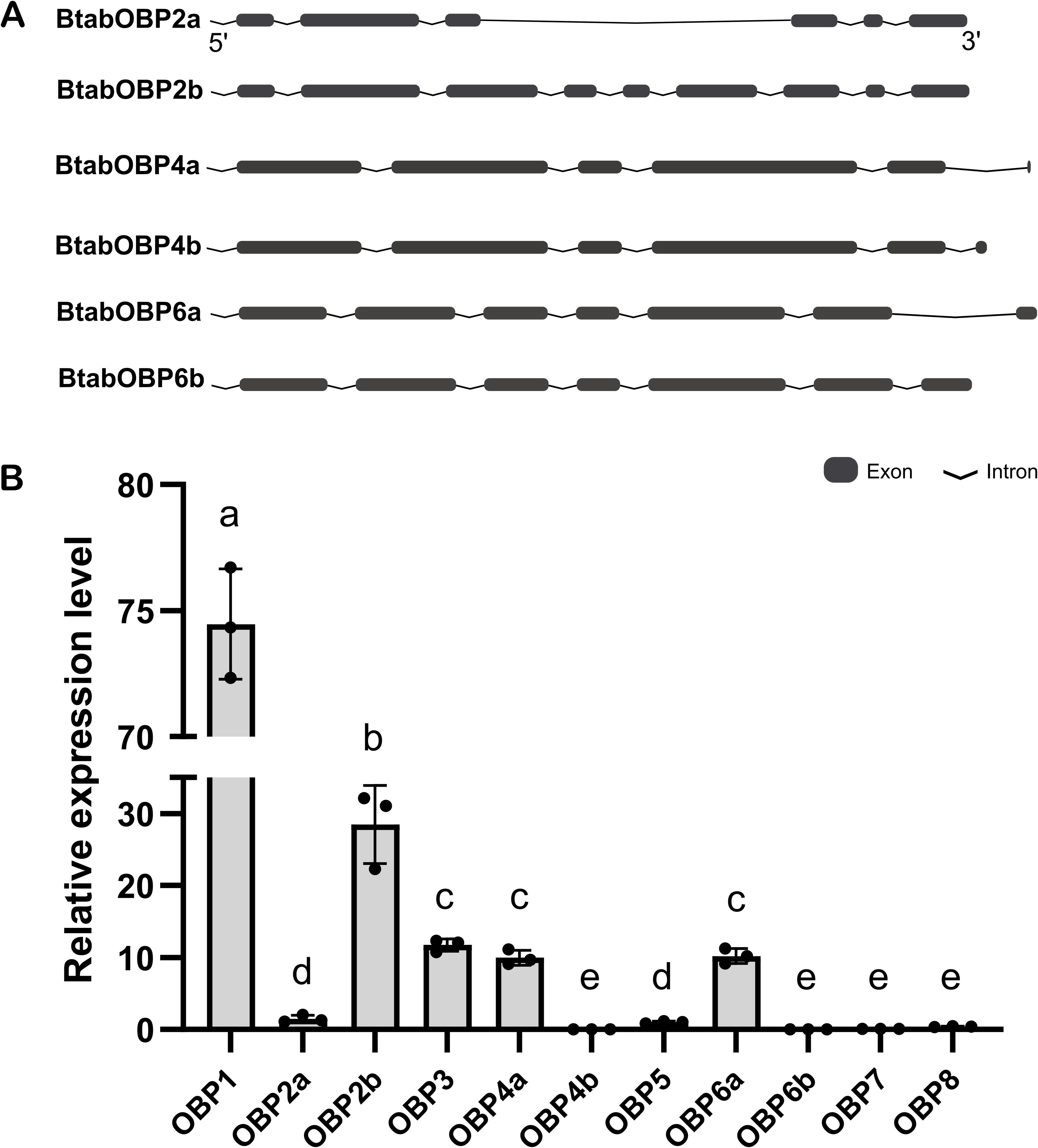
Identification of OBPs Splice Variants in *B. tabaci*. A: Gene structure of BtabOBP2a, BtabOBP2b, BtabOBP4a, BtabOBP4b, BtabOBP6a, and BtabOBP6b; B: Expression of OBP isoforms.

**Table 1.**
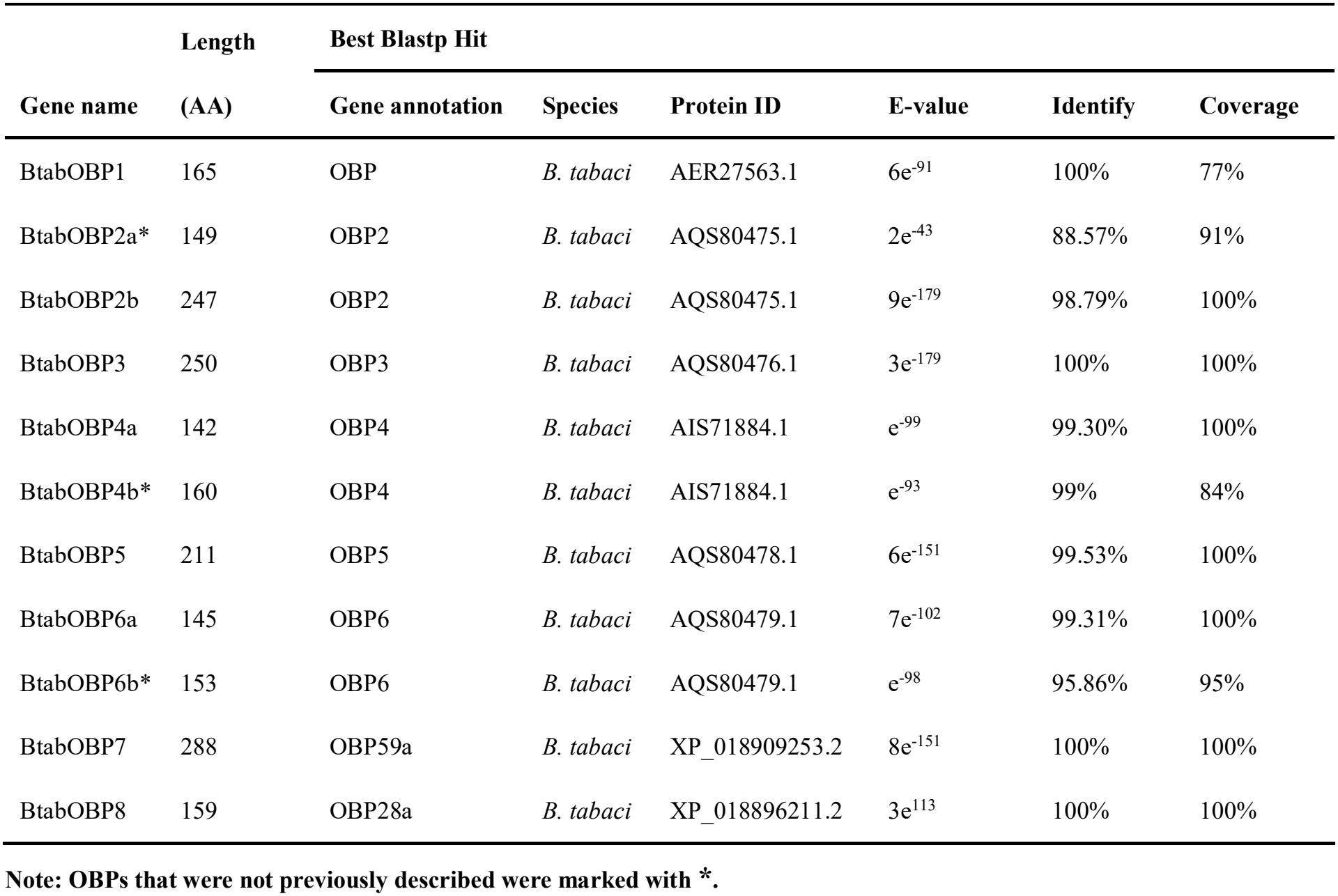
OBPs in *B. tabaci*.

Quantitative RT-PCR (RT-qPCR) revealed isoform-specific expression profiles (Fig. 1B). BtabOBP1 was the most abundant transcript, which is consistent with prior reports ^23,24^. Notably, the splice variants exhibited divergent expression levels: BtabOBP4a and BtabOBP6a were the dominant transcripts, whereas BtabOBP4b and BtabOBP6b were minimally expressed. Regarding the BtabOBP2 locus, although both BtabOBP2a and BtabOBP2b were highly expressed, BtabOBP2a exhibited significantly lower abundance than its counterpart.

### 2.2 Similar tissue- and stage-specific expression patterns of BtabOBP2a and BtabOBP2b

Female adults showed significantly higher expression of both isoforms than males, aligning with their greater reliance on olfactory cues for host selection and oviposition (Fig. 2A, C). Developmentally, expression of both isoforms peaked in 1st and 2nd instar nymphs, a critical stage for active host searching, with low levels detected in eggs and late-instar nymphs (Fig. 2A, C). Both isoforms exhibited head-enriched expression, consistent with canonical olfactory functions (Fig. 2B, D) ^29^.

**Figure 2.**
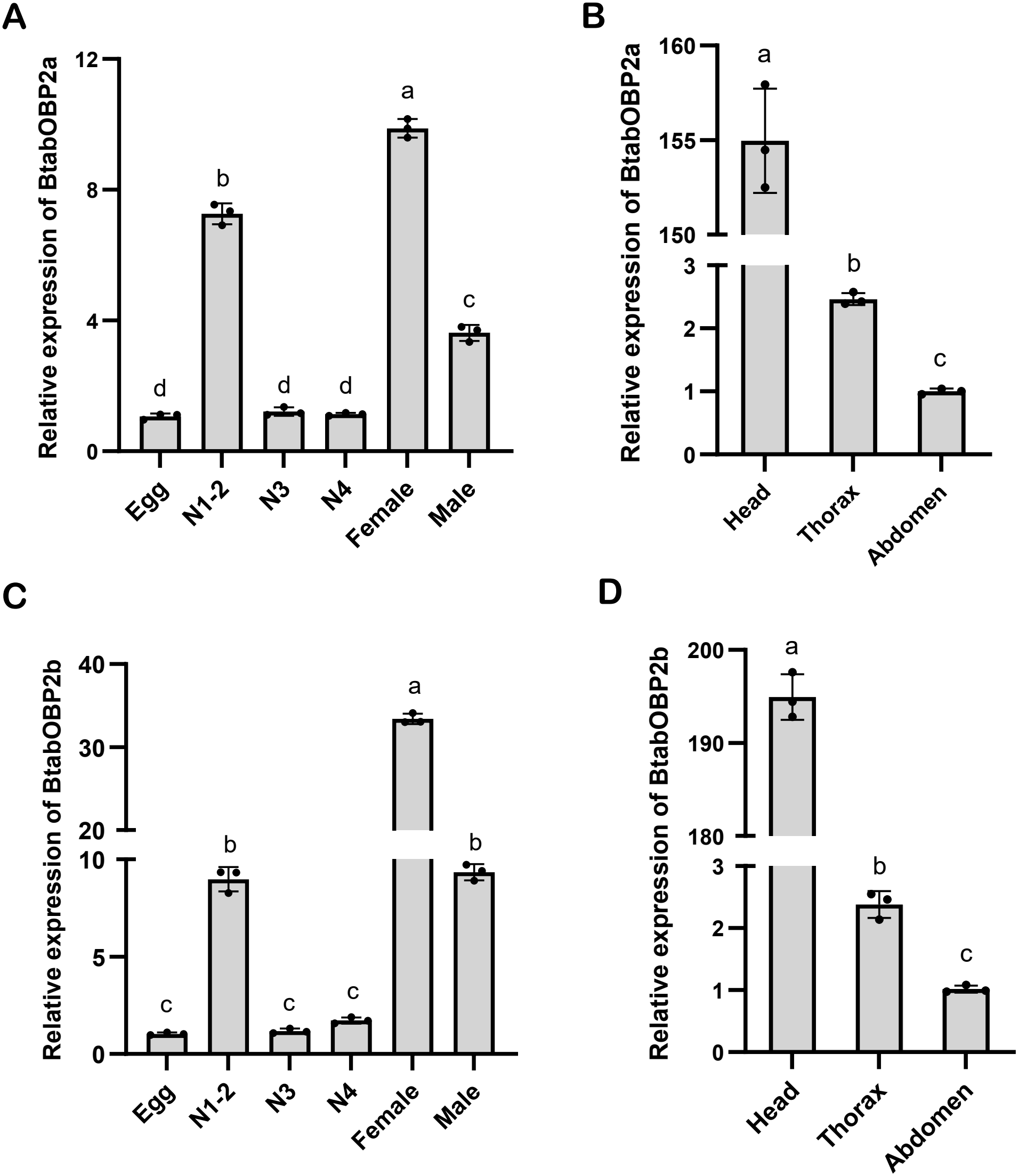
Relative expression levels of BtabOBP2a and BtabOBP2a in different developmental stages, female and male adults, and various tissues.

### 2.3 Divergent Ligand-Binding Specificities of BtabOBP2 Splice Variants

To characterize the ligand-binding profiles of the two isoforms, recombinant BtabOBP2a and BtabOBP2b were expressed, purified (Fig. 3A, B), and subjected to competitive fluorescence binding assays using 1-NPN as a probe. Both isoforms bound 1-NPN with moderate affinity, yielding dissociation constants (K_d_) of 1.89±0.21 μmol⋅L^−1^ for BtabOBP2a and 5.57±0.42 μmol⋅L^−1^ for BtabOBP2b (Fig. 3C). Screening against a library of 39 physiologically relevant ligands (including plant volatiles, secondary metabolites, and insecticides) (Table S1) revealed a striking functional dichotomy (Fig. 3 D, E). BtabOBP2a exhibited specific binding activity towards the neonicotinoid insecticides, imidacloprid and dinotefuran, with inhibition constants (K_i_) of 2.24±0.31 μmol⋅L^−1^ and 1.38±0.18 μmol⋅L^−1^, respectively (Fig. 3 D). In contrast, BtabOBP2b failed to bind any insecticides but showed affinity for plant-derived sesquiterpenes, specifically linalool (K_i_=2.10±0.22 μmol⋅L^−1^), β-caryophyllene (K_i_=1.36±0.14 μmol⋅L^−1^), and α-caryophyllene (K_i_=8.28±0.37 μmol⋅L^−1^) (Fig. 3E).

**Figure 3.**
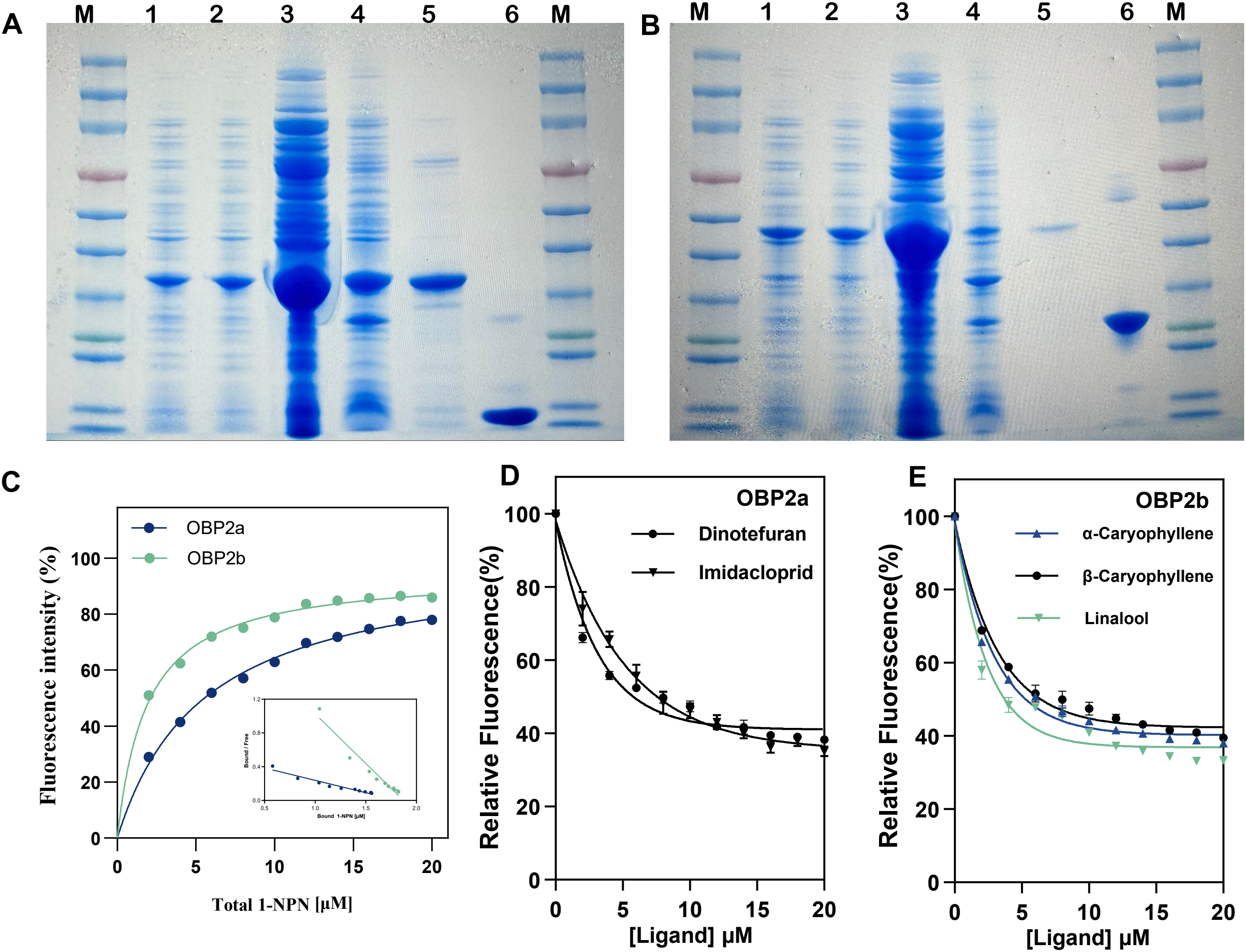
Binding Spectrum of BtabOBP2a/2b. A-B: SDS-PAGE results for purified BtabOBP2a and BtabOBP2b. C: Binding curve and Scatchard plot of fluorescent ligand 1-NPN to BtabOBP2a and BtabOBP2b; D: Fluorescence competitive binding curves of BtabOBP2a; E: Fluorescence competitive binding curves of BtabOBP2b. Note M: molecular weight markers, from the bottom: 12, 15, 20, 25, 35, 40, 55, 70, 100, 130, and 170 kDa. 1: Uninduced crude bacterial extracts; 2: Crude bacterial extracts after induction with 1 mM IPTG; 3: Supernatant after induction with 1 mM IPTG by sonication; 4: Inclusion body after induction with 1 mM IPTG by sonication; 5: Purified recombinant protein; 6: Recombinant protein after tag removal.

While our data confirm the previously reported binding of BtabOBP2b to β-caryophyllene ^26^, we did not observe significant interactions with α-pinene or β-pinene under our assay conditions. This discrepancy is likely attributable to differences in protein folding states or assay configurations rather than biological irrelevance. Collectively, these results demonstrate that alternative splicing of the BtabOBP2 locus generates isoforms with non-overlapping ligand repertoires, potentially optimizing the insect’s ability to detect both host cues and xenobiotics.

### 2.4 BtabOBP2a Contributes to Imidacloprid and Dinotefuran Resistance

Based on the binding affinity of BtabOBP2a for neonicotinoids, we hypothesized its involvement in insecticide resistance. We collected field populations of *B. tabaci* exhibiting high resistance levels to imidacloprid (62-fold) and dinotefuran (122-fold) (Table S2). RT-qPCR results showed that BtabOBP2a expression was significantly upregulated in both resistant strains compared to the susceptible strain (SS): 4-fold (females) and 2-fold (males) in Imidacloprid-resistant strains (IRS), and 8-fold (females) and 4-fold (males) in Dinotefuran-resistant strains (DRS) (Fig. 4A, B). Analysis of transcriptomic data from both resistant strains revealed a significant upregulation of BtabOBP2a, which was consistent with the results obtained from RT-qPCR (Fig. 4E). Additionally, exposure of SS flies to imidacloprid or dinotefuran also induced significant upregulation of BtabOBP2a (Fig. 4G, H). Concurrently, we observed that BtabOBP2b was significantly upregulated in insecticide-resistant strains and populations subjected to pesticide treatment (Fig. 4 C, D, F, I, J).

**Figure 4.**
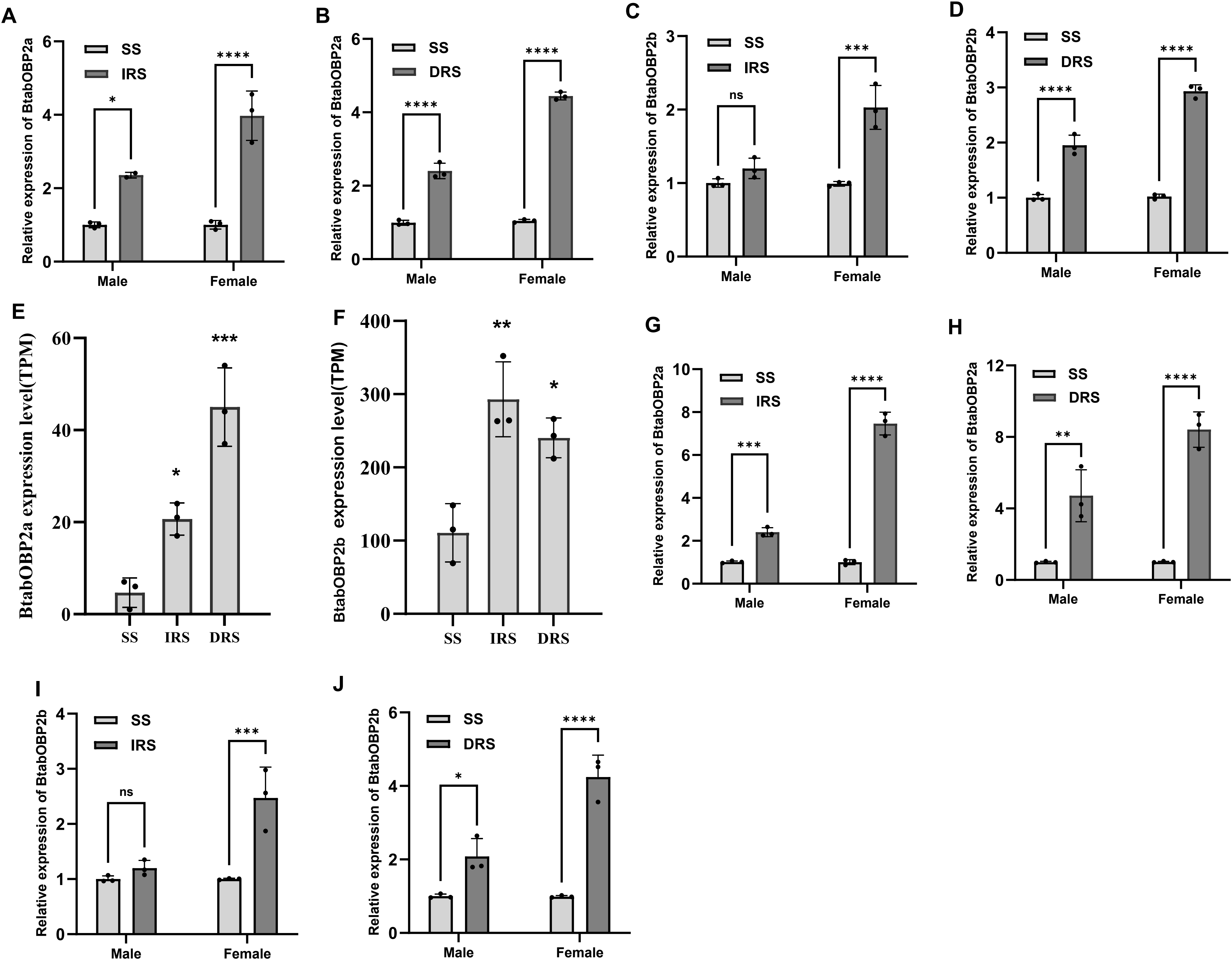
Expression profile of BtabOBP2a/2b in Insecticide-resistant strain. A. BtabOBP2a Expression in Imidacloprid-Resistant Strain. B. BtabOBP2a Expression in Dinotefuran-Resistant Strain. C. BtabOBP2b Expression in Imidacloprid-Resistant Strain. D. BtabOBP2b Expression in Dinotefuran-Resistant Strain. E. Transcriptome Analysis of BtabOBP2a Expression in Imidacloprid/dinotefuran-Resistant Strains. F. Transcriptome Analysis of BtabOBP2b Expression in Imidacloprid/dinotefuran-Resistant Strains. G. Expression of BtabOBP2a in response to imidacloprid treatment. H. Expression of BtabOBP2a in response to dinotefuran treatment. I. Expression of BtabOBP2b in response to imidacloprid treatment. J. Expression of BtabOBP2b in response to dinotefuran treatment.

RNA interference (RNAi) was performed to silence BtabOBP2 (dsOBP2, targeting conserved regions of both isoforms) and BtabOBP2b (dsOBP2b, isoform-specific) by feeding dsRNA in both IRS and DRS strains. Silencing efficiency reached approximately 80% for BtabOBP2a and 75% for BtabOBP2b at 48h post-treatment (Fig. 5A-H). Insecticide bioassays revealed that dsOBP2 treatment significantly increased mortality in both IRS and DRS strains, while dsOBP2b treatment did not affect mortality (Fig. 5I-L). These results raise the possibility that BtabOBP2a, but not BtabOBP2b, contributes to neonicotinoid resistance in *B. tabaci*.

**Figure 5.**
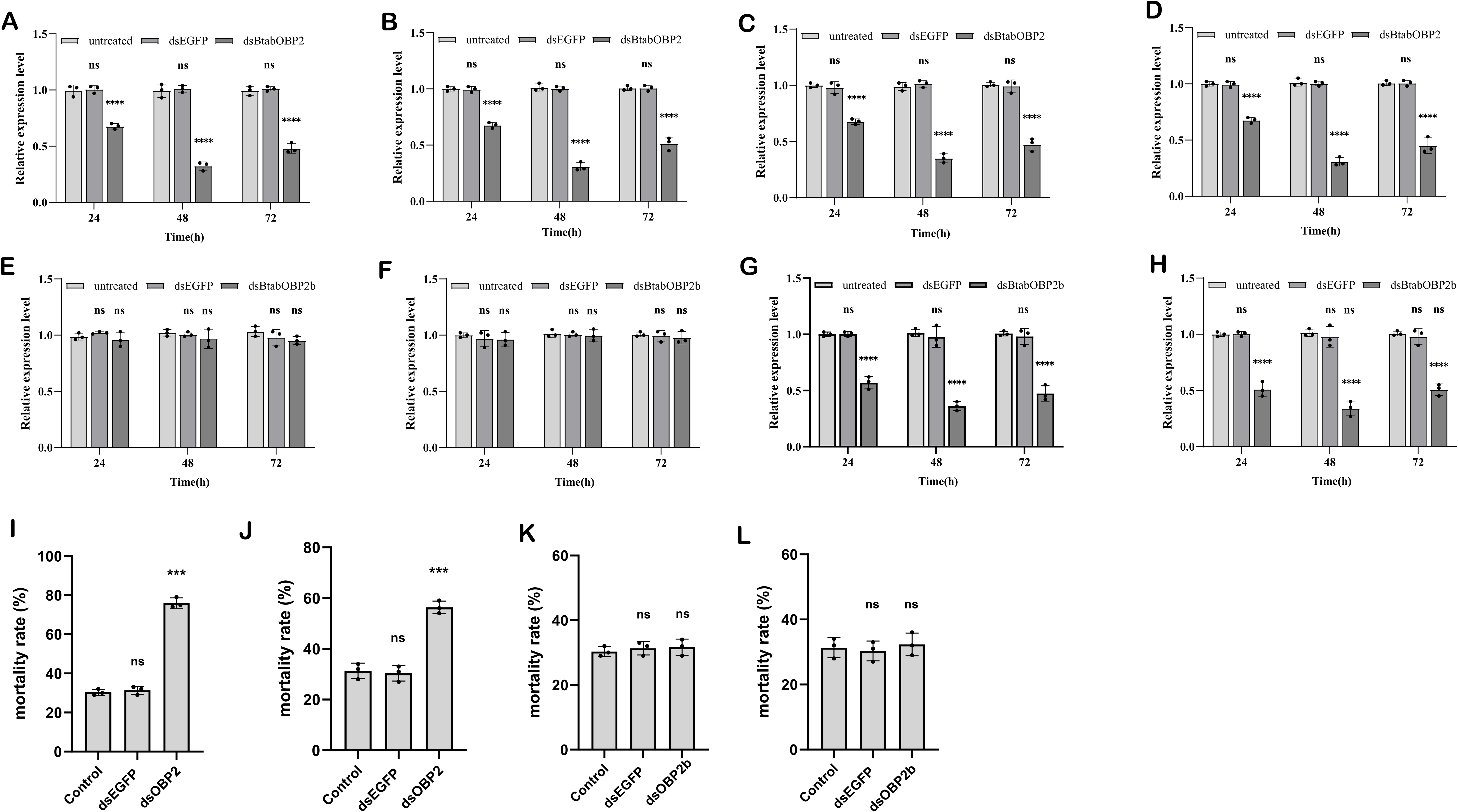
RNAi of BtabOBP2a and BtabOBP2b. A. Knockdown Efficiency of dsOBP2-Mediated RNAi on BtabOBP2a Expression in Female. B. Knockdown Efficiency of dsOBP2-Mediated RNAi on BtabOBP2a Expression in Male. C. Knockdown Efficiency of dsOBP2-Mediated RNAi on BtabOBP2b Expression in Female. D. Knockdown Efficiency of dsOBP2-Mediated RNAi on BtabOBP2b Expression in Male. E. Knockdown Efficiency of dsOBP2b-Mediated RNAi on BtabOBP2a Expression in Female. F. Knockdown Efficiency of dsOBP2b-Mediated RNAi on BtabOBP2a Expression in Male. G. Knockdown Efficiency of dsOBP2b-Mediated RNAi on BtabOBP2b Expression in Female. H. Knockdown Efficiency of dsOBP2b-Mediated RNAi on BtabOBP2b Expression in Male. I. Mortality of Imidacloprid-Resistant Strains Following dsOBP2-Mediated RNAi. J. Mortality of Dinotefuran-Resistant Strains Following dsOBP2-Mediated RNAi. K. Mortality of Imidacloprid-Resistant Strains Following dsOBP2b-Mediated RNAi. L. Mortality of Dinotefuran-Resistant Strains Following dsOBP2b-Mediated RNAi.

### 2.5 BtabOBP2b Mediates the Olfactory Response to Plant Volatiles

Competitive binding assays identified linalool and the sesquiterpenes α-/β-caryophyllene as ligands for BtabOBP2b. Behavioral assays confirmed that β-caryophyllene acts as a potent repellent against *B. tabaci* (Fig. 6A, B). Notably, we observed a striking sexual dimorphism in olfactory perception: while females exhibited dose-dependent repellency across all tested concentrations, males were only repelled at higher doses, showing no response at 0.002 ppm. In contrast to β-caryophyllene, α-caryophyllene failed to elicit any significant behavioral response (Fig. 6C, D).

**Figure 6.**
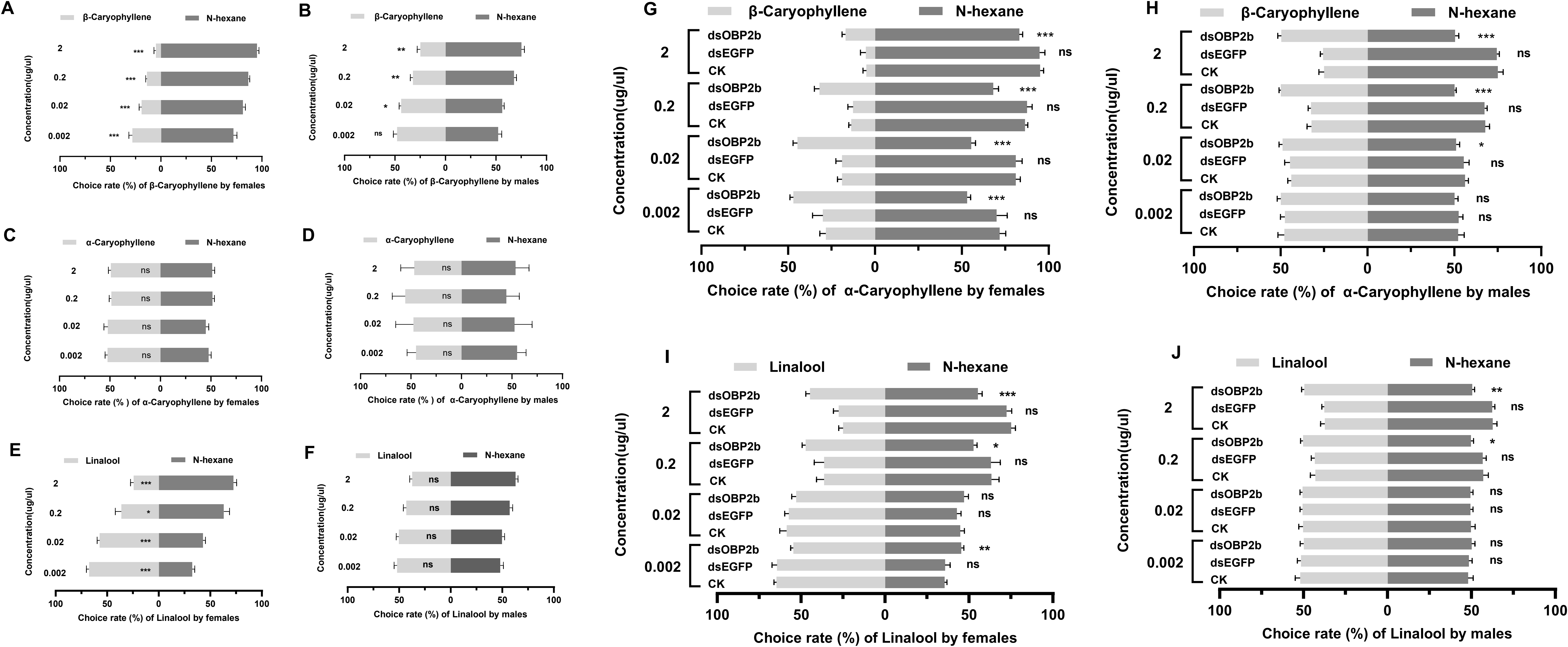
Behavioral experiments. A. Behavioral Response of Female Whiteflies to *β*-Caryophyllene. B. Behavioral Responses of Male Whiteflies to *β*-Caryophyllene. C. Behavioral Responses of Female Whiteflies to α-Caryophyllene. D. Behavioral Responses of Male Whiteflies to α-Caryophyllene. E. Behavioral Responses of Female Whiteflies to Linalool. F. Behavioral Responses of Male Whiteflies to Linalool. G. Behavioral Responses of Females to *β*-Caryophyllene following BtabOBP2b knockdown. H. Behavioral Responses of Males to *β*-Caryophyllene following BtabOBP2b knockdown. I. Behavioral Responses of Females to Linalool following BtabOBP2b knockdown. J. Behavioral Responses of Males to Linalool following BtabOBP2b knockdown.

Linalool exhibited a concentration-dependent dual effect, functioning as an attractant at low concentrations (0.002-0.02 ppm) and a repellent at high concentrations (0.2-2 ppm) (Fig. 6E). Intriguingly, this bimodal response was strictly sex-specific: females displayed robust attraction or repulsion depending on the dose, whereas males remained unresponsive to linalool at all concentrations tested (Fig. 6F).

To confirm the role of BtabOBP2b in mediating these behaviors, we silenced its expression via RNAi. Knockdown of BtabOBP2b significantly attenuated the repellent response of both sexes to β-caryophyllene across all tested concentrations (Fig. 6G, H, Table S4). For linalool, silencing BtabOBP2b reduced both the high-concentration repellency and the low-concentration attraction specifically in females (Fig. 6I, Table S4). Consistent with the behavioral phenotype, RNAi had no effect on male responses to linalool (Fig. 6J, Table S4). These results demonstrate that BtabOBP2b is essential for the perception of these key plant semiochemicals and underlies the observed sexual dimorphism in olfactory behavior.

### 2.6 Enhanced Olfactory Sensitivity in Insecticide-Resistant Strains

Although BtabOBP2b does not confer insecticide resistance directly, its expression was significantly elevated in both imidacloprid- and dinotefuran-resistant strains compared with the susceptible strain (Fig. 4 C, D, F, I, J). Given that BtabOBP2b is specialized in recognizing plant volatiles, we assessed whether this overexpression altered olfactory behavior.

Behavioral assays revealed a marked increase in olfactory sensitivity in resistant populations. For β-caryophyllene, while susceptible females exhibited dose-dependent repellency, susceptible males were only repelled at concentrations ≥ 0.02 ppm. In contrast, both resistant strains displayed significant repellency across all tested concentrations, regardless of sex (Fig. 7A-D, Table S4). Similarly, the repellent effect of linalool against *B. tabaci* was enhanced in these populations at concentrations ≥ 0.2 ppm (Fig. 7E-H, Table S4). Furthermore, resistant populations exhibited altered responses to linalool. Susceptible females were attracted to low concentrations of linalool, whereas resistant females showed either diminished attraction or enhanced repellency (Fig. 7E, G). Strikingly, linalool elicited no behavioral response in susceptible males, yet induced significant repellency in resistant males (Fig. 7F, H).

**Figure 7.**
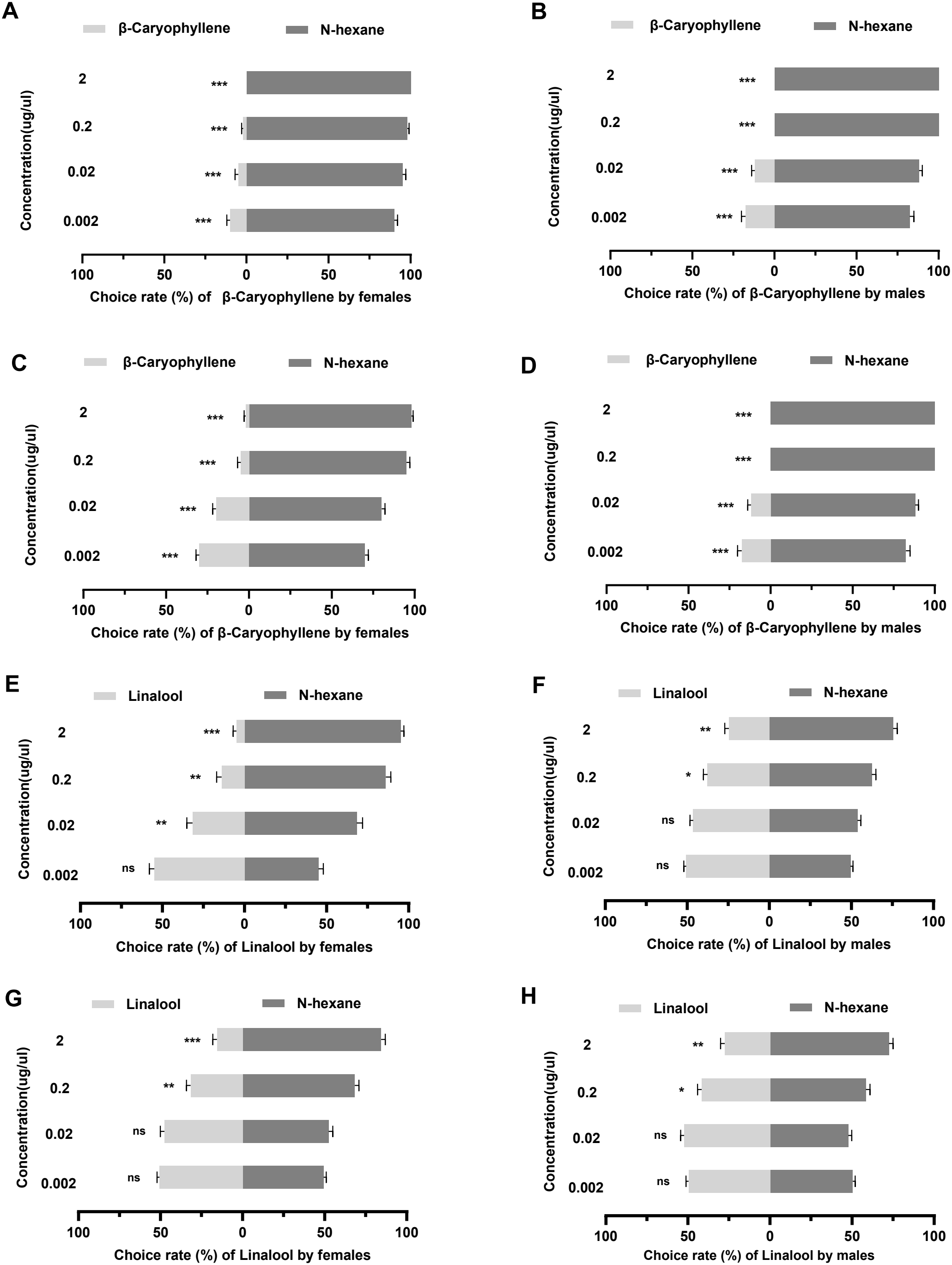
Behavioral experiments of insecticide-Resistant Strains. A. Behavioral Response of Imidacloprid-Resistant Strains to *β*-Caryophyllene in Females. B. Behavioral Responses of Imidacloprid-Resistant Strains to *β*-Caryophyllene of Males. C. Behavioral Responses of Dinotefuran-Resistant Strains to *β*-Caryophyllene of Females. D. Behavioral Responses of Dinotefuran-Resistant Strains to *β*-Caryophyllene of Males. E. Behavioral Responses of Imidacloprid-Resistant Strains to Linalool in Females. F. Behavioral Responses of Imidacloprid-Resistant Strains to Linalool in Males. G. Behavioral Responses of Dinotefuran-Resistant Strains to Linalool in Females. H. Behavioral Responses of Dinotefuran-Resistant Strains to Linalool in Males.

To further determine whether the upregulation of BtabOBP2b enhances the olfactory capability of resistant *B. tabaci*, we performed RNAi targeting BtabOBP2b in the two resistant strains. The results showed that knockdown of BtabOBP2b significantly impaired the olfactory responses of the resistant strains, and in some cases, the behavioral preference was even reversed (Fig. 8, Table S4). Specifically, after BtabOBP2b silencing, the avoidance rates toward β-caryophyllene were significantly reduced in both resistant strains (Fig. 8A-D). For linalool, RNAi-mediated knockdown of BtabOBP2b significantly decreased the avoidance rates at a high concentration (2 ppm) (Fig. 8E-H). At lower concentrations (0.02 ppm, 0.002 ppm), female whiteflies following BtabOBP2b knockdown exhibited attraction to linalool (Fig. 8C, E), similar to the susceptible strain, rather than the avoidance or neutral responses observed in the wild-type resistant strains (Fig. 7E, G).

**Figure 8.**
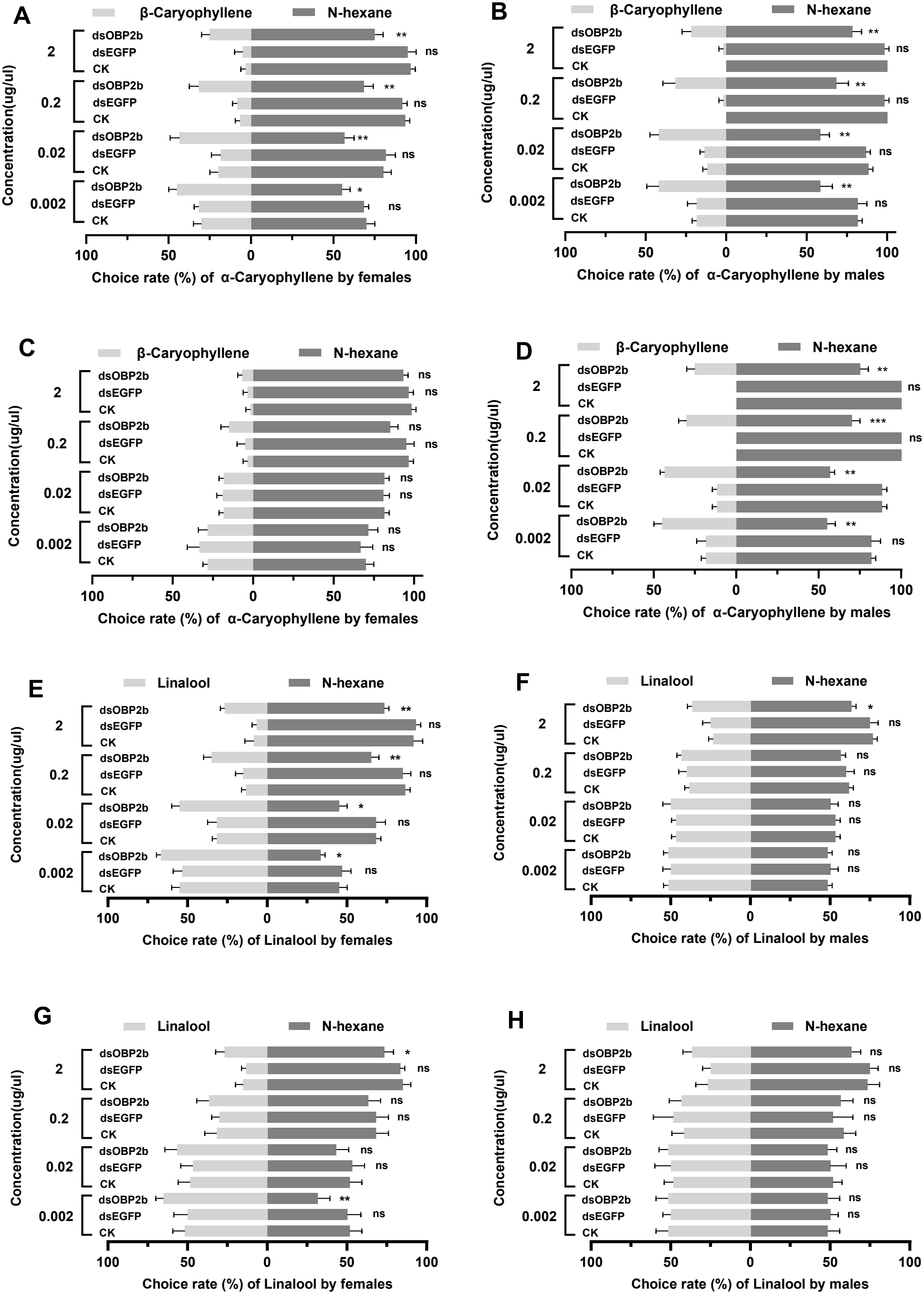
Behavioral experiments of insecticide-Resistant Strains following BtabOBP2b knockdown. A. Behavioral Response of Imidacloprid-Resistant Strains to *β*-Caryophyllene in Females following BtabOBP2b knockdown. B. Behavioral Responses of Imidacloprid-Resistant Strains to *β*-Caryophyllene of Males following BtabOBP2b knockdown. C. Behavioral Responses of Dinotefuran-Resistant Strains to *β*-Caryophyllene of Females following BtabOBP2b knockdown. D. Behavioral Responses of Dinotefuran-Resistant Strains to *β*-Caryophyllene of Males following BtabOBP2b knockdown. E. Behavioral Responses of Imidacloprid-Resistant Strains to Linalool in Females following BtabOBP2b knockdown. F. Behavioral Responses of Imidacloprid-Resistant Strains to Linalool in Males following BtabOBP2b knockdown. G. Behavioral Responses of Dinotefuran-Resistant Strains to Linalool in Females following BtabOBP2b knockdown. H. Behavioral Responses of Dinotefuran-Resistant Strains to Linalool in Males following BtabOBP2b knockdown.

These results demonstrate that the upregulation of BtabOBP2b in resistant strains may enhances the perception of host plant volatiles. This heightened olfactory acuity allows resistant whiteflies to more efficiently detect and avoid plant secondary metabolites, potentially influencing their foraging behavior and habitat selection in agroecosystems.

## 3. Discussion

This study presents the first demonstration that BtabOBP2 generates functionally distinct isoforms, BtabOBP2a and BtabOBP2b. These isoforms are differentially involved in pesticide resistance and plant volatile recognition, respectively. It showed that BtabOBP2a specifically binds to imidacloprid and dinotefuran, and its expression is significantly upregulated in imidacloprid-resistant and dinotefuran-resistant strains, and interference with its expression markedly reduces insecticide resistance (Fig. 4-5). Otherwise, BtabOBP2b binds to plant volatiles, linalool, β-caryophyllene and α-caryophyllene. RNAi target BtabOBP2b weakens whitefly behavioral responses to linalool and β-caryophyllene (Fig. 6). This "division of labor," in which a single gene performs distinct functions in plant volatiles recognition and insecticide resistance via alternative splicing, is unprecedented in studies of insect OBPs. Results also revealed that the upregulation of BtabOBP2b in resistant strains may enhance their olfactory capabilities (Fig. 7-8). Such coordinated elevation of insecticide resistance and olfactory sensitivity improves the competitive fitness of resistant whitefly populations. These findings not only deepen our understanding of the functional implications of alternative splicing in sensory biology, but also provide novel insights into the co-evolutionary mechanisms underlying insecticide resistance and host plant selection in agricultural pests.

Although genome-wide identification of OBPs has been performed in *B. tabaci* ^23, 24^, the exploration of their alternative splicing isoforms has not yet received sufficient attention. Given that different splice variants often exhibit distinct biological functions ^1^, overlooking these isoforms may lead to an underestimation of OBPs’ functional diversity. Integrated analysis of the genome and transcriptome of *B. tabaci* confirmed the presence of eight OBP genes, and the gene sequences matched those reported ^23,24^. Furthermore, BtabOBP2, BtabOBP4, and BtabOBP6 were found to generate previously uncharacterized splicing variants. These findings augment the *B. tabaci* gene set and provide foundational data for subsequent in-depth studies on OBP functions.

The observed peak in BtabOBP2a and BtabOBP2b expression during the 1st and 2nd instars aligns with the critical ecological window for host-seeking behavior in *B. tabaci* (Fig. 2). Early-instar nymphs are highly mobile immediately after hatching and rely heavily on airborne semiochemicals to locate suitable feeding sites ^30^. As soluble carriers in the olfactory recognition pathway, elevated expression of OBPs likely enhances chemoreceptor sensitivity and efficiency in young nymphs, thereby facilitating host colonization and survival. Conversely, the significant decline in expression during the 3rd and 4th instars may correlate with reduced mobility and an increased sessile lifestyle, diminishing the need for active environmental probing.

Extensive insecticide use has driven widespread resistance in *B. tabaci*, prompting intensive research into its underlying mechanisms, including MAPK signaling pathway and UDP-glycosyltransferases ^31,32^. While recent studies have implicated OBPs in insecticide resistance, evidence for their involvement in *B. tabaci* remains lacking. Here, we demonstrate that BtabOBP2a binds to imidacloprid and dinotefuran and is significantly upregulated in resistant strains; notably, induction was also observed in susceptible strains upon exposure, supporting its active role in the resistance mechanism (Fig. 3D, 4). Since the two alternative splice variants of BtabOBP2, BtabOBP2a and BtabOBP2b, share extensive sequence identity, a dsRNA targeting their common region was designed for functional analysis. Silencing this conserved region significantly increased the susceptibility of the resistant strain to both insecticides. In contrast, RNAi specifically targeting BtabOBP2b alone produced no detectable effect on mortality. Collectively, these results suggest that BtabOBP2a, rather than BtabOBP2b, may be the splice variant primarily contributing to insecticide resistance in *B. tabaci*. (Fig. 5). It should be noted that the functional assays were performed exclusively on female adults, as males were limited in number and generally exhibited lower vigour; whether BtabOBP2a contributes similarly to resistance in males remains to be determined.

Mechanistically, BtabOBP2a may confer resistance either by directly sequestering insecticides in the hemolymph or cuticle, or indirectly through interactions with downstream detoxification pathways (e.g., P450s, UGTs, esterases, or ABC transporters). Further studies are required to distinguish between these possibilities. Given that imidacloprid and dinotefuran are critical tools for controlling hemipteran pests due to their high efficacy and low mammalian toxicity, yet are increasingly compromised by field-evolved resistance ^33,34^, our results identify BtabOBP2a as a candidate non-target-site component. Suppression of this protein partially restores sensitivity, suggesting that BtabOBP2a could be explored as an auxiliary target within integrated resistance-management frameworks, pending validation of *in vivo* binding relevance and delivery approaches.

Most previous studies have focused on the recognition of plant volatiles by BtabOBPs ^25,35^. Although the chemosensory function of BtabOBP2b has been reported ^26^, our study expands its known ligand-binding spectrum and further verifies its key functional roles. Specifically, we characterized the binding properties of BtabOBP2b to three plant volatile ligands: linalool, α-caryophyllene and β-caryophyllene (Fig. 3E). All of these chemicals are typical plant-derived volatile organic compounds (VOCs) ^36,37^. β-Caryophyllene exhibits repellent and contact toxicity against *B. tabaci*, and formulations have been developed for pest management. Numerous studies have demonstrated that tomato (*Solanum lycopersicum* L.) releases this sesquiterpene as a major defensive compound upon infestation and damage by whiteflies ^38–40^. The compound was confirmed to repel *B. tabaci* significantly in this study (Fig. 6A, B). Linalool, a monoterpenoid alcohol widely present in aromatic plants, has strong repellent activity against a variety of agricultural pests ^37,41^. These biological properties make it a promising agent for developing eco-friendly pest control strategies. It has been demonstrated that linalool-loaded silica nanoparticle (SNP) nanoformulations exhibit significant antifeedant effects against *Spodoptera litura* (Fabricius) ^42^. We further verified the dual concentration-dependent effects of linalool on *B. tabaci*: repellency at high concentrations and attractiveness at low concentrations, consistent with previous findings ^36^ (Fig. 6E, F). Notably, we observed obvious sex-specific behavioral differences: males of the susceptible strain showed no response to linalool. This phenomenon may result from differential OBP expression or sex-specific variations in downstream neuronal circuits, both of which require further exploration. RNAi silencing of BtabOBP2b markedly impaired whitefly behavioral responses to β-caryophyllene and linalool, confirming that this protein plays a core role in chemoreception of these volatiles (Fig. 6G-J). α-Caryophyllene is also a plant volatile, yet no detectable chemosensory responses were observed in *B. tabaci*.

Although ligand-binding assays and RNAi functional validation demonstrate that BtabOBP2b does not directly bind to neonicotinoids or confer resistance (Fig. 3,5), we observed significant upregulation of BtabOBP2b in resistant populations and upon insecticide exposure (Fig. 4). Given that the two transcript isoforms share identical 5′-terminal and 3′-terminal exons and only diverge in internal exons generated by alternative splicing (Fig. 1A), we propose that BtabOBP2a and BtabOBP2b are under the control of a common cis-regulatory module. This may explain why transcriptional activation of BtabOBP2a upon insecticide exposure inadvertently results in co-expression of BtabOBP2b. Intriguingly, this ‘hitchhiking’ upregulation of BtabOBP2b appears to have profound ecological implications. As BtabOBP2b is specialized in recognizing plant volatiles (linalool and β-caryophyllene), its upregulated expression in resistant strains presumably enhances olfactory sensitivity. Experimental validation supported our hypothesis: behavioral assays indicated that the resistant strain exhibited relatively stronger olfactory ability than the susceptible strain. Considering that these three strains (one susceptible and two resistant strains) were collected from locations only 100 km apart, they appear to share a closely related genetic background, making them suitable for comparison. Additionally, RNAi targeting BtabOBP2b in the resistant strain led to a decrease in its olfactory ability, which was largely restored to the level of the susceptible strain. (Fig. 7-9). This suggests a pleiotropic effect of the resistance mechanism: while evolving to withstand chemical stress, the insects may simultaneously acquire an enhanced ability to detect plant volatiles. This unintended consequence may accelerate the spread of resistant alleles in the field by increasing the fitness of resistant individuals.

**Figure 9.**
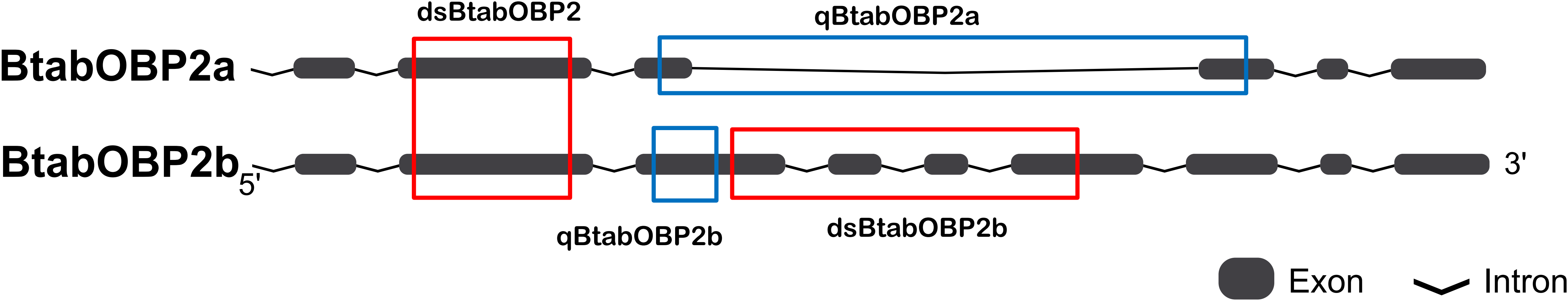
Target Regions of qPCR and dsRNA Primer Design for BtabOBP2

Alternative splicing generates transcriptomic diversity, enabling organisms to expand phenotypic plasticity without increasing gene number ^1^. While its roles in insect diapause ^43^ and reproduction ^44^ are established, the functional divergence of OBP splice variants remains poorly understood. Here, we demonstrate that BtabOBP2a and BtabOBP2b, derived from a single locus, have evolved distinct ligand specificities, one mediating insecticide interaction and the other plant volatile detection. This functional segregation suggests that insects exploit alternative splicing as an evolutionary strategy to decouple detoxification from chemoreception, thereby optimizing resource allocation at minimal genomic cost. Importantly, RNAi targeting the conserved regions of these variants would achieve a dual effect: impairing olfactory orientation while compromising insecticide tolerance, highlighting a promising synergistic strategy for whitefly management. Future studies should validate the efficacy of this dual-target RNAi approach in field trials, which may pave the way for developing novel RNA-based insecticides.

## 4. Materials and Methods

### 4.1. *B. tabaci* Strains and Chemicals

*B. tabaci* MED strains susceptible (SS), imidacloprid-resistant (IRS), and dinotefuran-resistant (DRS) were maintained on cotton plants under laboratory conditions (25 ± 1 °C, 55 ± 5% relative humidity, 16:8 h light: dark photoperiod). The SS samples were collected in 2023 from Yangzhou, Jiangsu province, China, and reared on plants without exposure to insecticides. IRS and DRS samples were collected from Changzhou, Jiangsu province, China, in 2024 and maintained under continuous selection pressure, with exposure to imidacloprid and dinotefuran. All adults used in bioassays, molecular analyses, and behavioral experiments were less than 3 days old. The chemical library screened included 9 insecticides, 19 plant volatiles, and 11 plant secondary metabolites (Table S2).

### 4.2 RNA Sequencing

Three biological replicates per strain (susceptible, imidacloprid-resistant, and dinotefuran-resistant *B. tabaci*) were analyzed. Each replicate consisted of 300 pooled adult insects for total RNA extraction using TRIzol reagent. Libraries were constructed with the NEBNext Ultra RNA Library Prep Kit and sequenced on an Illumina NovaSeq 6000 platform by Annoroad Gene Technology (Beijing, China). Raw reads are available in the NCBI SRA under accession numbers SRR38979795-SRR38979803.

### 4.3 Gene annotation of OBPs in the *B. tabaci* genome

Illumina RNA-Seq reads (accession numbers:ERR4373980-ERR4373994; SRR38979795-SRR38979803) were used. After quality control with fastp (v0.23.1) (S. Chen, Zhou, Chen, & Gu, 2018), clean reads were mapped to the *B. tabaci* reference genome (GenBank: GCA_918797505.1) using Bowtie2 (v2.1.0), and gene models were constructed with StringTie (v1.3.3b). Following transcriptome assembly, TransDecoder (v5.5.0) was employed to predict coding regions within the assembled transcripts. For gene functional annotation, predicted protein sequences were aligned against the KEGG, eggNOG, NR, and UniProt (Swiss-Prot) databases using DIAMOND (v2.1.8) with an E-value cutoff of 1e^-5^, retaining the best hit. PCR primers (Table S3) were designed based on the predicted sequences to validate splice variants of BtabOBPs. Amplification was carried out with 2 × TransStart FastPfu Fly PCR SuperMix (TransGen Biotech, Beijing, China).

To evaluate the expression levels of BtabOBP2 in susceptible and resistant strains, high-quality reads from susceptible and resistant strain samples (accession numbers: SRR38979795-SRR38979803) were aligned to the reference genome using hisat2(v2.2.2). Subsequently, RSEM (v1.3.3) ^45^ was employed to quantify mapped reads and calculate the Transcripts Per Million (TPM) values for BtabOBP2.

### 4.4 RNA Extraction and RT-qPCR

Total RNA was extracted from different adult tissues (head, thorax, abdomen) and developmental stages (eggs, 1st, 2nd, 3rd instar nymphs, pupae and adult) of *B. tabaci* by using TRIzol reagent (Invitrogen, Carlsbad, CA, USA) following the manufacturer’s protocol. First-strand cDNA was synthesized from RNA samples exhibiting an A₂₆₀/A₂₈₀ ratio of 1.8-2.1 and intact 28S/18S rRNA bands, using the HiScript IV 1st Strand cDNA Synthesis Kit (Vazyme, Nanjing, China), and stored at −20 °C. Approximately 6,000 adults were dissected to collect different tissues; around 4,000 individuals were collected for each developmental stage.

Gene-specific primers for BtabOBP2a and BtabOBP2b were designed using Primer Premier 6.0 (PREMIER Biosoft, Palo Alto, CA, USA) and validated by a 5-fold serial dilution of cDNA; amplification efficiencies ranged from 90% to 110% for all primer pairs. RT-qPCR was performed on an ABI 7500 Fast Real-Time PCR System (Applied Biosystems, Foster City, CA, USA) with SuperReal PreMix Plus (SYBR Green) (Tiangen, Beijing, China). The thermal cycling protocol consisted of 95 °C for 30 s, 40 cycles of 95 °C for 5 s and 60 °C for 32 s, followed by a melt-curve stage (95 °C for 15 s, 60 °C for 1 min, 95 °C for 30 s, 60 °C for 15 s). Relative expression levels of BtabOBP2a and BtabOBP2b were calculated using the 2^-ΔΔCt^ method (Livak and Schmittgen, 2001), with EF1-*α* and *β*-actin as endogenous references. Three biological replicates and four technical replicates were analyzed per sample.

### 4.5 Protein Expression and Purification

The coding sequences of BtabOBP2a and BtabOBP2b were predicted to contain signal peptides using SignalP 5.0 ^46^; regions encoding the mature proteins (without signal peptides) were amplified and cloned into the pET-32a (+) expression vector (Novagen, Madison, WI, USA). Constructs were transformed into *E. coli* BL21(DE3) competent cells (Vazyme, Nanjing, China). Protein expression was induced with 1 mM IPTG at 20 °C for 10 h when the OD₆₀₀ reached 0.6-0.8. Cells were harvested, lysed by sonication in binding buffer (50 mM Tris-HCl, 500 mM NaCl, 20 mM imidazole, pH 7.5), and the soluble fraction was purified by Ni-NTA affinity chromatography ^47^. The fusion tag was removed by incubation with enterokinase at 25 °C for 12 h. The cleavage mixture was passed through the Ni-NTA column again, and the flow-through containing the untagged target protein was collected. The buffer was exchanged to storage buffer (50 mM Tris-HCl, 100 mM NaCl, pH 7.5) using a 10-kDa cutoff centrifugal filter unit (Millipore, Burlington, MA, USA). Protein purity was confirmed by SDS-PAGE, and concentration was determined with a Bradford Protein Assay Kit (Beyotime, Shanghai, China) ^48^.

### 4.6 Fluorescent Competitive Binding Assay

Binding assays were conducted on an F-2700 fluorescence spectrophotometer (Hitachi, Tokyo, Japan) equipped with a 1-cm path length quartz cuvette. The fluorescent probe 1-*N*-phenylnaphthylamine (1-NPN) and all competing ligands were dissolved in HPLC-grade methanol as 1 mM stock solutions. To determine the affinity of 1-NPN for the recombinant proteins, a 2 μM protein solution in 50 mM Tris-HCl buffer (pH 7.4) was titrated with 1-NPN to final concentrations of 2-20 μM. For competitive binding, mixtures containing 2 μM protein and 2 μM 1-NPN were titrated with each competitor at final concentrations of 2-20 μM ^49^. The dissociation constant (K_d_) of the 1-NPN-protein complex was derived from Scatchard analysis. The binding affinity of each competitor, expressed as the inhibition constant (K_i_), was calculated using the equation: K_i_ = [IC₅₀] / (1 + [1-NPN] / K_1-NPN_), where [IC₅₀] is the ligand concentration causing 50% displacement of the probe, and [1-NPN] is the free concentration of 1-NPN (Qu et al., 2022).

### 4.7 Bioassays

Adults *B. tabaci* MED were tested with dinotefuran and imidacloprid (purity ≥ 95%) using a leaf-dip based on Luo ^50^. Leaf discs (2 cm diameter) cut from cotton leaves were dipped into serial dilutions of neonicotinoids for 20s and laid abaxial side down on a bed of agar (2%) with the base of a plastic Petri-dish (2 cm diameter). After leaf disc drying, 25 females were aspirated into a small vial and placed onto each treated leaf disc. Petri-dishes were inverted and held in a 14h photoperiod at 26 ± 1 °C for 48 h, after which, mortality was assessed under a binocular microscope. Adults showing no sign of movement were scored as dead. Bioassays consisted of 4 biological replicates at 5 concentrations. Bioassays evaluating pesticide toxicity were performed exclusively on female adults. Male adults were excluded owing to their low abundance and poor tolerance, which prevented successful completion of toxicity experiments.

### 4.8 Induction of BtabOBP2 Expression by Imidacloprid and Dinotefuran

Three-day-old susceptible adults were exposed to the LC₃₀ of imidacloprid or dinotefuran using a leaf-dipping method as above. After 24 h of continuous exposure, surviving adults were collected for total RNA extraction. The relative expression levels of BtabOBP2a and BtabOBP2b were measured by RT-qPCR and normalized to EF1-*α* and *β*-actin. A control group was exposed to leaf discs treated with distilled water containing 0.1% Triton X-100. Three independent biological replicates were performed per treatment.

### 4.9 dsRNA Synthesis and RNA Interference (RNAi)

To investigate the functions of BtabOBP2a and BtabOBP2b, two dsRNAs were synthesized: dsOBP2, targeting a shared exon of BtabOBP2 to silence both isoforms simultaneously, and dsOBP2b, targeting a unique exon of BtabOBP2b for isoform-specific knockdown (Fig. 9, Table S3). A dsRNA targeting EGFP (dsEGFP) served as the negative control. DNA templates flanked by T7 promoter sequences were amplified by PCR and used for *in vitro* transcription with the T7 High-Efficiency Transcription Kit (Vazyme). The synthesized dsRNA was purified, quantified, and diluted to a working concentration of 500 ng/μL in nuclease-free water. Adults were starved for 2 h, then fed a 30% (w/v) sucrose solution containing 0.5 μg/μL dsRNA. Three independent biological replicates were established for each treatment (dsOBP2, dsOBP2b, dsEGFP). Samples were collected at 24, 48, and 72 h post-feeding to assess knockdown efficiency by qPCR. Approximately 25 RNAi-treated females were transferred onto each disc with LC₂₀ or LC₃₀ of each insecticide to evaluate mortality.

### 4.10 Behavioral Assay

Behavioral responses of *B. tabaci* MED adults to three plant volatiles (linalool, β-caryophyllene, α-caryophyllene) were examined in a Y-tube olfactometer (custom-built, 2.5 cm inner diameter, 15 cm arm length). Stock solutions (2,000 ng/μL in n-hexane) were stored at −20 °C and diluted to five test concentrations (0.2, 2, 20, 200, and 2,000 ng/μL) immediately before use ^20^. Adults were starved for 2 h prior to testing. In each trial, 10 μL of the test solution was applied to a filter paper strip and placed in one arm of the olfactometer; the opposite arm received 10 μL of pure n-hexane as a control. Charcoal-filtered, humidified air was passed through both arms at a constant flow rate of 0.3 L/min ^26^. An adult was released at the base of the Y-tube per replicate, and the number of individuals moving more than 5 cm into either arm and remaining there for at least 5 min was recorded. Each concentration was tested 60 times, individuals with no choice behavior were excluded from statistical analysis, and the positions of treatment and control arms alternated between trials. The olfactometer was cleaned with ethanol and baked at 200 °C for 2 h between tests to eliminate odorant residues.

### 4.11 Statistical Analysis

All statistical analyses and graphs were generated using GraphPad Prism 10.1.2 (GraphPad Software, San Diego, CA, USA). Data are presented as mean ± standard error (SE). Where assumptions were met, parametric analyses (Student’s t-test, one-way or two-way ANOVA) were applied; otherwise, non-parametric alternatives (Mann-Whitney *U* test, Kruskal-Wallis test) were used. RT-qPCR data (log_2_-transformed 2^⁻ΔΔCt^ values) are shown as mean ± SE, and One-way ANOVA followed by Tukey’s HSD post-hoc test was used for multiple comparisons. K_i_ from fluorescence assays were derived from nonlinear regression fitting of competitive binding curves. Differences in choice rate in behavioral assay were determined by Pearson’s chi-squared test. Statistical significance is denoted as follows: P< 0.05 (*), P< 0.01 (**), P< 0.001 (***), and P< 0.0001 (****), and “ns” indicates no significant difference (P > 0.05) between the compared groups.

## CrediT authorship contribution statement

CL and HWL conceived and designed the experiments. YXS, HWL, and CG conducted the experiments and analyzed the data. YXS, HWL, XGZ and MHA wrote the manuscript. All authors contributed to the article and approved the submitted version.

## Acknowledgements

We are grateful to Professor Zhiguang Yuchi, Tianjin University, for his valuable guidance and insightful suggestions regarding data analysis in this work.

